# SPIN90 is required for myofibre contraction and peripheral myonuclear positioning

**DOI:** 10.64898/2026.12.07.771927

**Authors:** Inês Faleiro, Edgar R. Gomes

## Abstract

Myonuclei move from the centre to the periphery of skeletal myofibres during muscle formation and centrally located myonuclei are found in multiple muscle disorders. This movement depends on myofibril contraction and on actin remodelling by Arpc5L-containing Arp2/3 complexes. SPIN90 is an Arp2/3 activator abundantly expressed in striated muscle, but its function in skeletal muscle is unknown. We found that SPIN90 is required for myonuclei to reach the periphery of myofibres. SPIN90 depletion does not affect sarcomere formation, nuclear spreading along the myofibre axis, or desmin organisation, unlike depletion of the Arp2/3 subunit Arpc5L. Instead, SPIN90-depleted myofibres contract rarely, respond poorly to electrical stimulation, and contract out of register with the stimulus. Total Nav1.4, the sodium channel that initiates the muscle action potential, is unchanged upon SPIN90 depletion, but its pool at the sarcolemma (plasma membrane) is reduced. Because contraction is required to move myonuclei to the periphery, we propose that SPIN90 positions myonuclei by sustaining sarcolemmal Nav1.4. Therefore, myonuclear positioning depends not only on the cytoskeleton that moves myonuclei but also on the membrane excitability that drives contraction.

**Summary Statement:** SPIN90 keeps the sodium channel Nav1.4 at the surface of muscle fibres; without it, fibres contract poorly and their nuclei do not move out to the periphery, where they normally sit in mature muscle.

## Introduction

Skeletal muscle is a highly organised, striated tissue specialized for movement, posture, and metabolic regulation. The fundamental cellular unit of skeletal muscle, the myofibre, is a large syncytial cell formed through the fusion of mononuclear myoblasts during myogenesis, resulting in a multinucleated structure (Millay, 2022). This fusion process is accompanied by tightly coordinated nuclear positioning events, which are essential for establishing proper cellular architecture and ensuring optimal contractile and metabolic function (Roman and Gomes, 2018). Newly fused nuclei first centralize through the action of dynein motors and microtubule (MT) networks, which pull nuclei toward the centre of the fibre (Cadot *et al*., 2012). Subsequently, myonuclei align longitudinally and begin to spread along the central axis of the myofibre, a process largely driven by kinesin motors acting on MT arrays (Metzger *et al*., 2012; Wilson and Holzbaur, 2015; Gimpel *et al*., 2017).

As differentiation progresses, myonuclei move from the central region toward the periphery of the myofibre controlled by molecular pathways involving BIN1 and N-WASP (Falcone *et al*., 2014). This movement relies on the interplay between myofibril crosslinking, contractile activity, and nuclear mechanical properties (Roman *et al*., 2017). The crosslinking of myofibrils mediated by the intermediate filament protein desmin is driven by Arpc5L-containing Arp2/3 complexes. Interestingly, Arpc5-containing Arp2/3 complexes are not involved in nuclear position, but instead are involved in the formation of the transverse triads (Roman *et al*., 2017; Roman and Gomes, 2018).

SPIN90, an Arp2/3 activator abundantly expressed in striated muscle, represents a potentially important but understudied regulator of myofibre formation and nuclear positioning (Lim *et al*., 2001). Known to interact with WASP family proteins and to promote the formation of linear actin filaments, SPIN90 has established roles in modulating actin architecture such as the cortical actin (Fukuoka *et al*., 2001; Wagner *et al*., 2013; Cao *et al*., 2020; Liu *et al*., 2025; Francis *et al*., 2025; Cao *et al*., 2025 preprint). More recently, SPIN90 was found to preferentially activate Arpc5L-containing Arp2/3 complexes to modulate leading edge lamellipodia in migrating cells (Cao *et al*., 2025 preprint).

In cardiac muscle, SPIN90 localizes to Z-discs, and disruption of SPIN90 leads to defects in sarcomeric organisation (Lim *et al*., 2001). Despite its high expression in skeletal muscle and its connections to actin-regulating pathways, the contribution of SPIN90 to muscle differentiation and nuclear positioning has not yet been determined.

Given the roles of actin remodelling and the Arp2/3 complex in skeletal muscle differentiation, we asked whether SPIN90 contributes to peripheral myonuclear positioning during myofibre formation.

## Results

### SPIN90 depletion disrupts peripheral myonuclear positioning

Given the established role of Arpc5L-containing Arp2/3 complexes in myonuclear positioning and the preferential activity of SPIN90 within these complexes, we investigated whether SPIN90 contributes to skeletal muscle differentiation by regulating nuclear positioning during myofibre formation (Fig. 1A) (Cao et al., 2025 preprint). To this end, we depleted SPIN90 in myofibres using two independent siRNA duplexes targeting distinct regions of the transcript and evaluated peripheral myonuclear positioning. Efficient SPIN90 knockdown was confirmed by RT–qPCR analysis of siRNA-treated myofibres (Fig. 1B). Loss of SPIN90 did not impair early myogenic differentiation, as evidenced by the normal formation of sarcomeric structures and the preserved striated pattern of α-actinin and titin (Fig. 1C-E). In contrast, loss of SPIN90 impaired the peripheral localisation of myonuclei compared with control myofibres (Fig. 1F).

**Figure 1.**
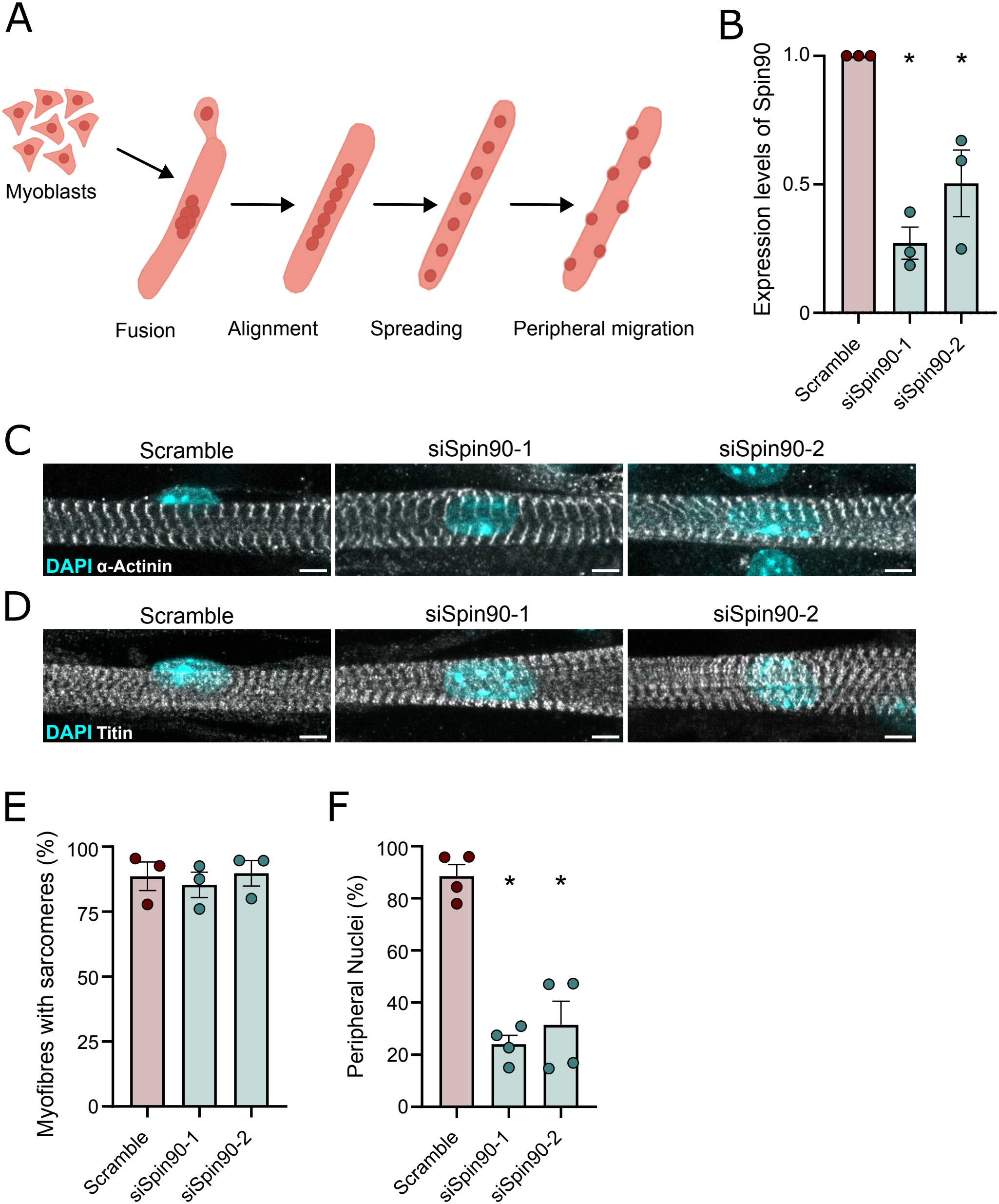
SPIN90 depletion impairs myonuclear movement to the periphery. **A.** Schematic representation of nuclear positioning during skeletal muscle differentiation. After myoblast fusion, nuclei become aligned and spread along the longitudinal axis, and subsequently migrate toward the cell periphery during myofibre maturation. **B.** Quantification of SPIN90 mRNA levels following siRNA-mediated depletion. Data represent three independent experiments. Bars indicate mean ± SEM. *P<0.05, unpaired two-tailed Student’s t-test, compared with scramble control. **C.** Representative immunofluorescence images of myofibres stained for α-actinin. Nuclei are stained with DAPI. Scale bar: 5 μm. **D.** Representative immunofluorescence images of myofibres stained for titin. Nuclei are stained with DAPI. Scale bar: 5 μm. **E.** Quantification of myofibres displaying sarcomeres, evaluated by the striated patterns of α-actinin and titin. Data represent three independent experiments. Bars indicate mean ± SEM. **F.** Quantification of myonuclei positioned at the myofibre periphery. Data represent four independent experiments. Bars indicate mean ± SEM. *P<0.05, unpaired two-tailed Student’s t-test, compared with scramble control.

### Loss of SPIN90 does not impair myonuclear spreading or desmin organisation

To investigate the mechanisms underlying defective myonuclear positioning, we first examined whether SPIN90 influences the initial phase of myonuclear spreading along the longitudinal axis of differentiating myofibres. Quantification of myofibres with clustered myonuclei and calculation of the nuclear spreading factor (the observed mean internuclear distance divided by the maximal mean distance possible for that myofibre length; values close to 1 indicate evenly spread myonuclei) revealed no significant differences between control and SPIN90 depleted conditions (Fig. 2A-C; exact P values are given in the legend). These data indicate that SPIN90 depletion does not detectably impair the early redistribution of myonuclei prior to their peripheral movement. We next examined desmin organisation, as proper desmin network assembly is required to crosslink myofibrils and generate the compressive forces that displace myonuclei toward the periphery in a mechanism dependent on Arpc5L containing Arp2/3 complexes (Roman *et al*., 2017). As expected, Arpc5L but not Arpc5 depletion impaired desmin organisation (Fig. 2D-F). However, SPIN90 knockdown had no detectable effect on desmin patterning (Fig. 2D-F). Quantification of the percentage of myofibres with organised desmin confirmed that desmin dependent cytoskeletal architecture remains intact in the absence of SPIN90 (Fig. 2E). Nuclear spreading depends on MT organisation and is required for peripheral myonuclear positioning (Gimpel *et al*., 2017; Roman and Gomes, 2018). Previous work has suggested a link between SPIN90 and microtubule organisation (You *et al*., 2017). As nuclear spreading (Fig. 2A-C), but not peripheral positioning (Fig. 1F), remained intact in SPIN90-deficient myofibres, our findings suggest that the failure of myonuclei to reach the periphery is not a consequence of defective myonuclear distribution and is therefore unlikely to result from the previously described microtubule-related functions of SPIN90. The subsequent phase of myonuclear movement toward the periphery relies on desmin organisation and myofibrillar crosslinking, a process regulated by Arpc5L (Roman *et al*., 2017). Desmin organisation was likewise unaffected, arguing against a role for SPIN90 in this Arpc5L-dependent step.

**Figure 2.**
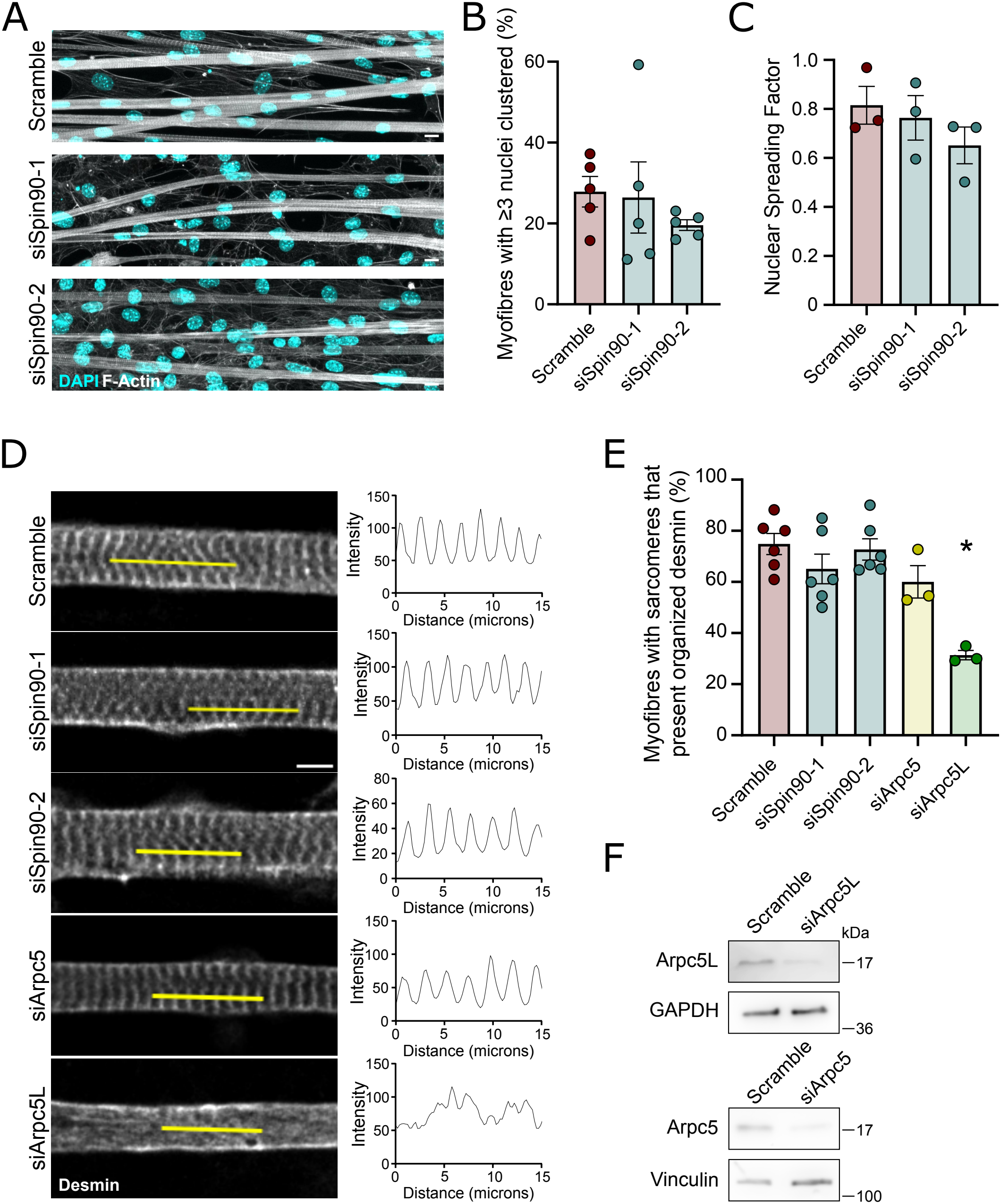
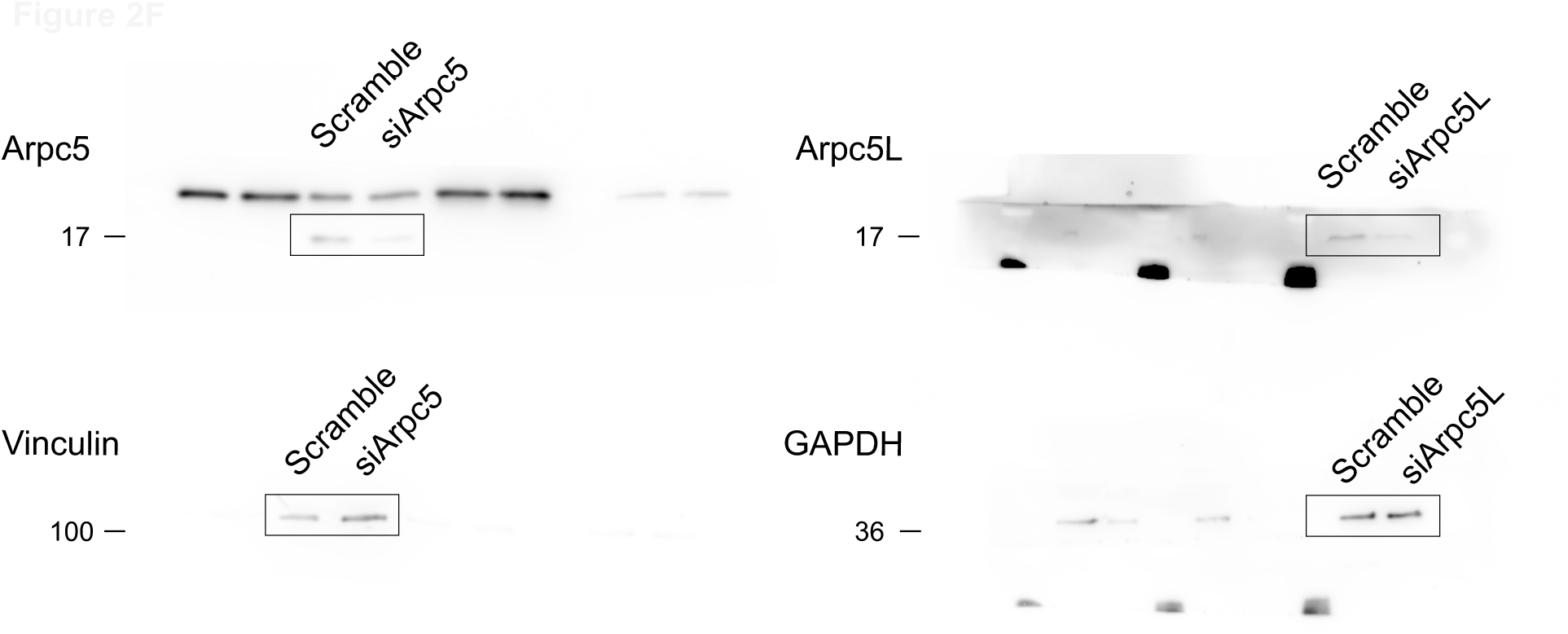
SPIN90 is dispensable for myonuclear spreading and desmin organisation. **A.** Representative immunofluorescence image of myofibres stained for filamentous actin (F-actin). Nuclei are stained with DAPI. Scale bar: 5 μm. **B.** Quantification of myofibres containing three or more clustered nuclei. Data represent five independent experiments. Bars indicate mean ± SEM. No significant difference versus scramble control (siSpin90-1, P=0.8845; siSpin90-2, P=0.0727). **C.** Quantification of the nuclear spreading factor. Data represent three independent experiments. Bars indicate mean ± SEM. No significant difference versus scramble control (siSpin90-1, P=0.6882; siSpin90-2, P=0.2023). **D.** Representative immunofluorescence image of myofibres stained for desmin, with plot profiles shown on the right corresponding to the highlighted region. Scale bar: 5 μm. **E.** Quantification of myofibres with sarcomeres exhibiting organised desmin. Data represent six independent experiments for siSpin90 and three independent experiments for siArpc5/siArpcL, respectively. Bars indicate mean ± SEM. *P<0.05, unpaired two-tailed Student’s t-test, compared with scramble control. siSpin90-1, P>0.9999; siSpin90-2, P>0.9999; siArpc5, P>0.9999; siArpc5L, P=0.0266. **F.** Representative immunoblot showing Arpc5L and Arpc5 protein levels in myofibre lysates. Vinculin served as a loading control.

### SPIN90 depletion reduces spontaneous and evoked myofibre contraction

Since contraction is also involved in myonuclear movement to the periphery during myofibre maturation, we next examined whether SPIN90 depletion affects myofibre contractility. We began by assessing the percentage of myofibres that contract spontaneously and found that SPIN90-depleted myofibres exhibited a marked reduction in spontaneous contractions (Fig. 3A,B; scoring criteria for all contraction and calcium analyses are provided in Materials and Methods). To determine whether these myofibres were still capable of contracting when stimulated, we tested their response to electrical stimulation. Our results show that in the absence of SPIN90, myofibres respond less efficiently to electrically evoked stimuli than controls (Fig. 3C,D). Moreover, whereas in control myofibres contraction timing is synchronized with the stimulation, SPIN90-depleted myofibres display contraction peaks that are not associated with the electrical stimulus (Fig. 3E). We next asked whether this impaired response could be attributed to altered calcium dynamics. Using a GCaMP fluorescence reporter, we monitored calcium release upon electrical stimulation. In control myofibres, calcium release was tightly coupled to the stimulation timing, whereas SPIN90-depleted myofibres exhibited calcium peaks that were not synchronized with the electrical stimulus, suggesting a defect at or upstream of calcium release (Fig. 3F). Quantification of the percentage of synchronous myofibres, defined as those in which contractions occurred only in response to electrical pulses, revealed a decrease in SPIN90-depleted myofibres (Fig. 3G). In all conditions, contractions and calcium transients remained coupled to each other. SPIN90 is therefore required for myofibres to contract in register with depolarization, raising the possibility that its loss compromises the contractility that drives myonuclei to the periphery.

**Figure 3.**
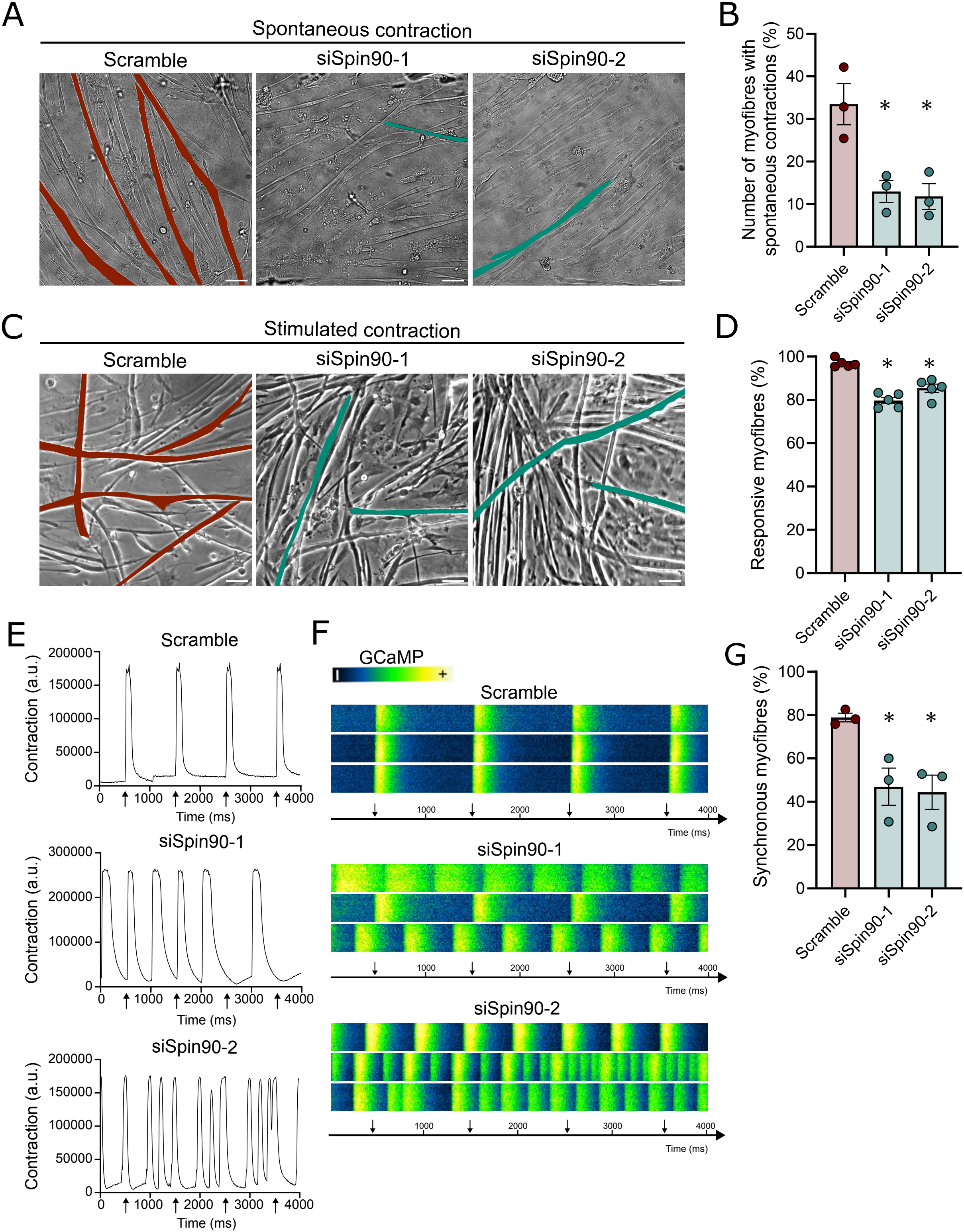
Myofibre contraction is impaired following SPIN90 depletion. **A.** Representative brightfield images showing myofibres that contracted spontaneously. Contracting myofibres are highlighted by filled colour overlays. Scale bar: 50 μm. **B.** Quantification of spontaneous contractions. Data represent three independent experiments. Bars indicate mean ± SEM. *P<0.05, unpaired two-tailed Student’s t-test, compared with scramble control. **C.** Representative brightfield images of myofibres contracting in response to electrical stimulation. Contracting myofibres are highlighted by filled colour overlays. Scale bar: 50 μm. **D.** Quantification of contractions elicited by electrical stimulation. Data represent five independent experiments. Bars indicate mean ± SEM. *P<0.05, unpaired two-tailed Student’s t-test, compared with scramble control. **E.** Representative contraction trace from electrically stimulated myofibres. Black arrows indicate the timing of electrical pulses. **F.** Subcellular GCaMP fluorescence kymographs from three different control (Scramble) or SPIN90-depleted myofibres are shown. Black arrows indicate electrical pulses. **G.** Quantification of the percentage of synchronous myofibres. Data represent four independent experiments. Bars indicate mean ± SEM. *P<0.05, unpaired two-tailed Student’s t-test, compared with scramble control.

### Membrane localisation of Nav1.4 is impaired in SPIN90-depleted myofibres

Our previous work demonstrated that inhibition of voltage-gated sodium (Nav) channels with tetrodotoxin (TTX), a specific Nav inhibitor that impairs myofibre contraction (Charuk and Holland, 1983; Chen and Chung, 2014), prevents the peripheral positioning of myonuclei (Roman *et al*., 2017). Therefore, we tested whether SPIN90 regulates Nav1.4 channels, the predominant sodium channel responsible for action potential initiation and propagation in skeletal muscle fibres (Fu *et al*., 2011). To this end we examined the expression and subcellular localisation of Nav1.4 following SPIN90 depletion. Whereas SPIN90 loss did not affect total Nav1.4 protein levels, as assessed by Western blotting (Fig. 4A), it altered the channel’s localisation. Scoring myofibres for the presence of a Nav1.4 signal at the sarcolemma (the plasma membrane of the myofibre) showed that fewer SPIN90-depleted myofibres displayed one (Fig. 4B,C), and measuring the sarcolemma-to-intracellular fluorescence intensity ratio in individual myofibres confirmed the reduction (Fig. 4D). These findings indicate that SPIN90 is required for proper targeting or maintenance of Nav1.4 at the sarcolemma. Given the essential role of Nav1.4 in membrane excitability, its mislocalisation may compromise excitation–contraction coupling and thereby contribute to the contractile defects observed upon SPIN90 loss (Fig. 4E). The mechanism by which SPIN90 regulates Nav1.4 localisation remains unclear. SPIN90 regulates cortical actin organisation by activating the Arp2/3 complex to nucleate unbranched filaments, which are elongated by the formin mDia1 (Cao *et al*., 2020). SPIN90-nucleated unbranched actin has recently been shown to regulate focal adhesion maturation and membrane-associated mechanics, consistent with a broader role for SPIN90 in organizing cortical actin scaffolds that support membrane protein/complex stability (Pollard et al., 2026 preprint). Given that the cortical actin cytoskeleton plays an important role in regulating the organisation of plasma membrane proteins (Jaqaman *et al*., 2011) and in myofiber function *in vivo* (Pereira *et al.,* 2026) our findings suggest that SPIN90 may influence the membrane localisation of Nav1.4 by modulating the cortical actin network. Alternatively, SPIN90 may regulate Nav1.4 trafficking to the sarcolemma. Nav1.4 is synthesized in the rough endoplasmic reticulum and trafficked through the Golgi apparatus before being inserted into the plasma membrane (Tomaselli and Farinelli, 2018; Solé and Tamkun, 2020), while SPIN90 has previously been implicated in intracellular trafficking and vesicular dynamics (Kim *et al*., 2019). Thus, loss of SPIN90 may impair one or more steps in the delivery of Nav1.4 to the membrane.

**Figure 4.**
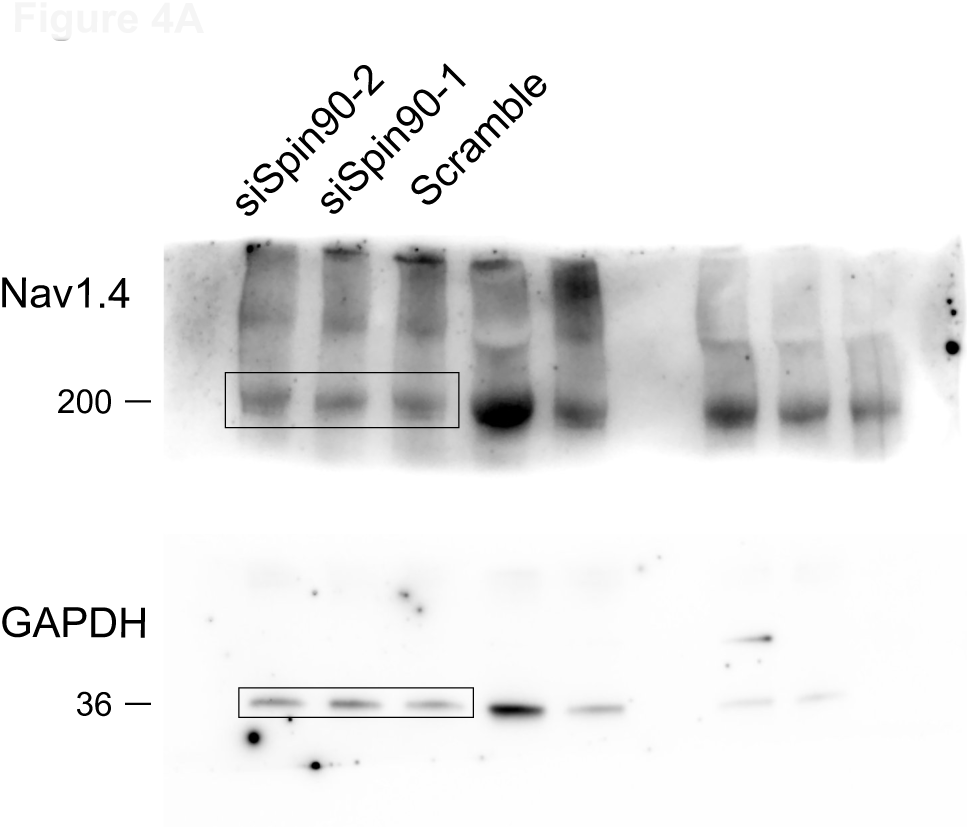
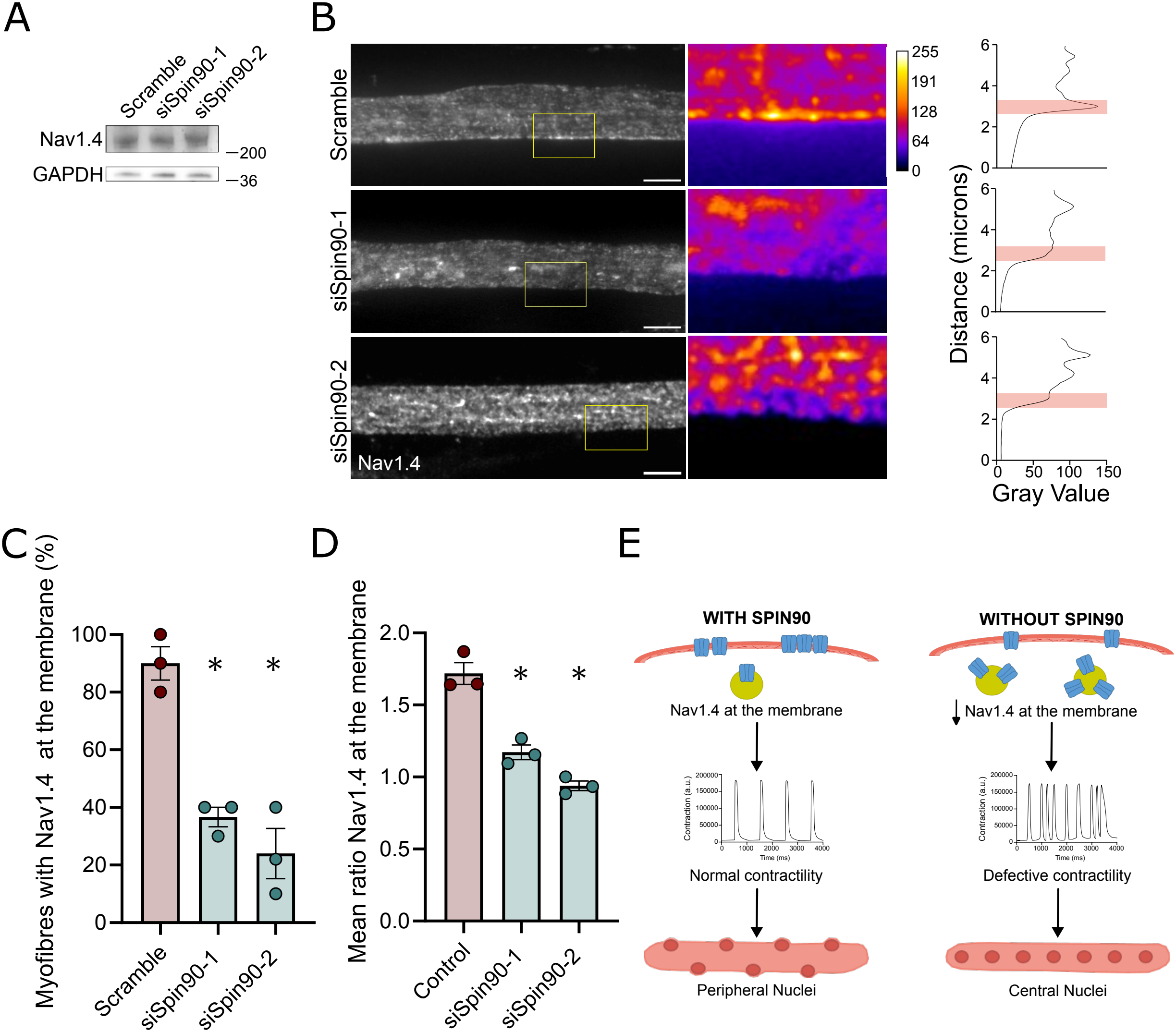
Nav1.4 fails to accumulate at the membrane in SPIN90 depleted myofibres. **A.** Representative immunoblot from three independent experiments showing Nav1.4 protein levels in cell lysates. GAPDH served as a loading control. **B.** Representative images of myofibres stained for Nav1.4 channels. Scale bar: 5 μm. Selected regions are displayed using a Fire LUT to facilitate visualization of signal distribution. Line-scan fluorescence intensity profiles across the fibre width show a pronounced peak of Nav1.4 signal at the sarcolemma (red bar) in scramble control myofibres, whereas this peripheral peak is diminished in SPIN90-depleted (siSpin90) myofibres. **C.** Quantification of the percentage of myofibres with Nav1.4 at the sarcolemma. Data represent three independent experiments. Bars indicate mean ± SEM. *P<0.05, unpaired two-tailed Student’s t-test, compared with scramble control. **D.** Quantification of the mean sarcolemma-to-intracellular Nav1.4 fluorescence intensity ratio. Data represent three independent experiments. Bars indicate mean ± SEM. *P<0.05, unpaired two-tailed Student’s t-test, compared with scramble control. **E.** Model summarising the proposed mechanism. With SPIN90, Nav1.4 channels are localized at the membrane and myofibres contract, resulting in the correct positioning of the myonuclei at the periphery. Without SPIN90, Nav1.4 channels are not in the cell membrane, contraction is impaired and myonuclei are centrally located.

Collectively, our findings place SPIN90 upstream of myofibre contractility rather than of the earlier cytoskeletal steps of myonuclear movement, and identify the surface abundance of Nav1.4 as the most likely point at which SPIN90 regulates myonuclear positioning. We did not test whether myonuclear position in turn affects Nav1.4 targeting. Such feedback is plausible since Nav1.4 mRNA is concentrated at the neuromuscular junction in adult muscle (Awad et al., 2001), and the distribution of mRNAs in myofibres depends on the position of their nucleus of origin and on microtubule-based transport (Pinheiro et al., 2021; Denes et al., 2021). Central myonuclei could therefore move the site of Nav1.4 synthesis away from the sarcolemma and reinforce the contraction defect. We have no evidence for or against local translation of Nav1.4 in our system. More generally, because contraction is required for myonuclei to reach the periphery (Roman et al., 2017), any perturbation that lowers myofibre excitability is expected to leave myonuclei central. Central myonuclei reported after other perturbations may thus partly reflect impaired contraction, and contractility should be assessed before a direct role in nuclear movement is concluded. Because mislocalized nuclei are a hallmark of various muscular dystrophies, and Nav1.4 dysregulation itself contributes to dystrophic muscle pathology, impaired SPIN90 function could contribute to disease pathology (Hirn *et al*., 2008). Future studies could clarify whether SPIN90 regulates the trafficking machinery or whether its effect on Nav1.4 is mediated by cytoskeletal remodelling.

## Materials and methods

### Primary Cell Culture and Differentiation Induction

All animal procedures were approved by the relevant institutional ethics committee and carried out in compliance with the National Research Council Guide for the Care and Use of Laboratory Animals. In vitro myofibres were established from primary myoblasts obtained from mixed-sex C57BL/6 mice aged 5–7 days, following a previously reported protocol (Pimentel *et al*., 2017). Tibialis anterior, extensor digitorum longus, gastrocnemius, and quadriceps muscles were excised, collected in ice-cold PBS, and mechanically dissociated. Tissue fragments were enzymatically digested in DPBS containing collagenase type V (Sigma) and dispase II (Roche) for 90 min at 37°C under agitation. Digestion was stopped by the addition of IMDM supplemented with GlutaMAX, 10% fetal bovine serum (FBS), and 1% penicillin–streptomycin. After removal of tissue debris by centrifugation at 75 × g for 5 min, cells were pelleted by centrifugation at 350 × g for 5 min and resuspended in growth medium. To reduce fibroblast contamination, cells were pre-plated for 4 h, after which the non-adherent fraction was collected, centrifuged, and seeded at a density of 2.2 × 10⁵ cells/ml in IMDM containing GlutaMAX and 20% FBS. Cells were cultured in 35-mm Ibidi dishes coated with 1% Matrigel diluted in IMDM with GlutaMAX. Following 3 days of expansion, myogenic differentiation was initiated by replacing the growth medium with IMDM containing GlutaMAX, 10% horse serum, and 100 ng/ml recombinant agrin. On the subsequent day, cultures were overlaid with an ice-cold mixture of 50% Matrigel in differentiation medium and supplied with fresh medium. Analyses were performed 4–5 days after the onset of differentiation.

### siRNA Transfections

siRNA transfections were performed using Lipofectamine RNAiMAX (Thermo Fisher Scientific) following the manufacturer’s instructions. The culture medium was replaced 24 hours after transfection. Details of all siRNAs used in this study are listed in Supplementary Table 1.

### Single-myofibre contraction and calcium transient assays

Live-cell imaging was conducted using different microscopy systems according to the experimental application. Spontaneous myofibre contractions were imaged in brightfield mode using a Visitech VT-iSIM microscope equipped with a 40× objective. Spontaneous contractile activity was quantified as the percentage of myofibres in the field of view that contracted at least once during a 5-min recording; at least 6 fields and at least 30 myofibres were scored per condition in each experiment. For electrically stimulated contraction assays, myofibres were cultured in 35 mm FluoroDishes (World Precision Instruments) and analysed after 4–5 days of differentiation. Phase-contrast time-lapse imaging was performed on a Nikon Eclipse Ti microscope fitted with a 20× air objective (NA 0.45). Higher-resolution recordings were acquired using a Cell Observer SD microscope (Zeiss) operating in widefield mode and equipped with a 63× Plan-Apochromat DIC oil-immersion objective (NA 1.40, WD 0.19 mm). Contractions were induced by electrical field stimulation using a MyoPacer system (IonOptix), delivering pulses of 10 V at 1 Hz with a pulse duration of 20 ms. Myofibres were recorded for 4 s (4 pulses). A myofibre was scored as responsive when it contracted after at least 2 pulses. Contraction traces were obtained from the time-series recordings. A myofibre was scored as synchronous when it contracted the expected number of times during the recording period based on the stimulation frequency, with no contractions observed between stimulation pulses. To monitor intracellular calcium dynamics, myofibres were transduced at the onset of differentiation (day 0) with AAV9-CAG-GCaMP6s (1 µL/mL; Addgene #100844) (Chen *et al*., 2013). GCaMP fluorescence was subsequently recorded on the Cell Observer SD platform using widefield fluorescence microscopy. All live-cell imaging experiments were performed under controlled environmental conditions at 37°C and 5% CO₂.

### Immunofluorescence

Cells were fixed in 4% paraformaldehyde for 10 min at room temperature and subsequently permeabilized with 0.5% Triton X-100 in PBS for 10 min. Samples were then blocked for 30 min at room temperature in PBS supplemented with 5% BSA and 5% goat serum. Primary and secondary antibodies were diluted in PBS containing 1% BSA and 0.1% saponin. Primary antibody incubations were carried out overnight at 4°C, followed by three washes in PBS (20 min each) and incubation with the appropriate secondary antibodies for 1 h at room temperature. All washing steps were performed in PBS. Nuclear staining was performed using 4′,6-diamidino-2-phenylindole (DAPI; Sigma-Aldrich, #09542) diluted 1:10,000 in PBS and added together with the secondary antibodies. Coverslips were mounted using Fluoromount-G (Labclinics, #00-4958-02). Details of all antibodies used in this study are provided in Supplementary Table 2. Fluorescence images were acquired using a Zeiss LSM 980 laser-scanning confocal microscope equipped with a 40×/1.10 NA water-immersion objective.

### Western Blot

Cell lysates were prepared in 100 mM Tris-HCl (pH 8.0) containing 1% SDS. Samples were mixed with Laemmli loading buffer and denatured at 95°C for 5 min. Proteins were separated on 4–15% precast polyacrylamide gels (Bio-Rad, #4561084) and transferred onto nitrocellulose membranes at 100 V for 1 h. Membranes were blocked in Tris-buffered saline containing 0.1% Tween-20 (TBS-T) and 5% non-fat dry milk, followed by incubation with primary antibodies overnight at 4°C. After three washes in TBS-T (10 min each), membranes were incubated with HRP-conjugated secondary antibodies for 1 h at room temperature. Membranes were then washed three additional times in TBS-T (10 min each) before signal detection. Chemiluminescent signals were developed using Amersham ECL Select Western Blotting Detection Reagent (Cytiva, #RPN2235) and imaged with an Amersham ImageQuant 800 system (Cytiva). Details of all antibodies used in this study are provided in Supplementary Table 2. Original blots are provided in Supplementary Figure 1.

### RNA isolation and quantitative RT-PCR

Total RNA was extracted using TRIzol Reagent (Invitrogen, #15596018). Following removal of the culture medium, cells were lysed directly in 400 µL of TRIzol and incubated for 5 min at room temperature. Chloroform was then added to separate the aqueous and organic phases. After centrifugation at 12,000 × g for 15 min at 4°C, the aqueous phase was transferred to a new tube and RNA was precipitated with isopropanol. Samples were centrifuged at 12,000 × g for 10 min at 4°C, and the resulting RNA pellet was washed with 75% ethanol. Following an additional centrifugation step (7,500 × g, 5 min, 4°C), the pellet was air-dried and resuspended in RNase-free water. RNA was solubilized by incubation at 60°C for 12 min.

Complementary DNA (cDNA) synthesis was performed using the NZY First-Strand cDNA Synthesis Kit (NZYTech, #MB125), according to the manufacturer’s instructions. Quantitative real-time PCR (RT-qPCR) was carried out on a ViiA™ 7 Real-Time PCR System (Applied Biosystems) using PowerUp SYBR Green Master Mix (Applied Biosystems, #A25918). Relative transcript abundance was calculated using the formula 2^(Ct reference − Ct target), where Ct values correspond to the mean threshold cycle obtained from technical triplicates. U6 snRNA was used as the reference transcript for normalization. Primer sequences are listed in Supplementary Table 3.

### Data Analysis and statistics

The nuclear spreading factor was calculated as the ratio between the observed average internuclear distance and the maximal theoretical average distance predicted from the myofibre length, providing a measure of nuclear distribution along the myofibre. Myonuclei were scored as clustered when three or more nuclei were in contact with each other. Desmin organisation was assessed by generating fluorescence intensity line profiles using a 15 µm line with a width of 3 pixels. Lines were placed parallel to the long axis of the myofibre, away from nuclei. Myofibres were scored as Desmin-organised when a striated Desmin pattern was present along more than 50% of the myofibre length. Line profiles from organised myofibres showed regularly spaced fluorescence intensity peaks, whereas disorganised myofibres showed irregular peak spacing and amplitudes. Ca²⁺ dynamics were analysed from GCaMP fluorescence recordings by generating kymographs along a 5.6 µm-wide line region of interest (ROI).

For Nav1.4 localisation analysis, fluorescence intensity profiles were obtained using a 125 × 90 pixel ROI. A myofibre was scored as having sarcolemmal Nav1.4 when the line-scan profile exhibited a clearly identifiable peak at the sarcolemma that was higher than the surrounding intracellular fluorescence intensity. All myofibres were included in the ratio analysis. The Nav1.4 membrane-to-cytoplasm ratio was calculated by dividing the fluorescence intensity values measured at the cell membrane by the mean fluorescence intensity of the cytoplasm.

All image analysis was performed using ImageJ software (v1.53t). All graphs were plotted using Prism GraphPad (version 8.4.3 of GraphPad Software Inc.) and formatted in Inkscape (version 1.2.2). Statistical tests were performed using Prism GraphPad (version 8.4.3 of GraphPad Software Inc.). Unpaired two-tailed t-test was performed to infer statistical significance between two groups. For experiments with five experimental conditions, statistical differences among groups were evaluated using the Kruskal-Wallis test, followed by Dunn’s multiple comparisons test for post hoc pairwise comparisons. Each data point is one independent experiment, in which at least 30 myofibres were scored per condition. Exact P values for comparisons described as not significant are given in the figure legends. Statistical significance is represented as follows: *P<0.05. Error bars represent the standard error of the mean.

## Acknowledgements

We thank the members of the Gomes, Way, and Moores laboratories, in particular to LuYan Cao, for their support, helpful discussions, and valuable comments on this work. We thank the technical support of the Bioimaging Platform of the Gulbenkian Institute for Molecular Medicine, funded by PPBI-POCI-01-0145-FEDER-022122.

## Author contributions

E.R.G. conceived the study. I.F. performed the experiments and analysed the data. All authors reviewed and approved the final manuscript.

## Data, code, and materials availability

All data are available in the main text or the supplementary materials.

## Competing interests

The authors declare no competing interests.

## Funding

This work was supported by a European Research Council (ERC) grant (No. 810207) under the European Union’s Horizon 2020 Research and Innovation Programme, awarded to Edgar Gomes, Carolyn Moores, and Michael Way. This work was supported by GIMM-CARE (funded by the European Union under grant agreement No. 101060102. GIMM-CARE is co-funded by the Portuguese Government, the Foundation for Science and Technology (FCT), ARICA – Investimentos, Participações e Gestão, Jerónimo Martins, the Gulbenkian Institute for Molecular Medicine, and CAML – Lisbon Academic Medical Centre) [doi.org/10.3030/101060102], and by national funds through FCT under the Associate Laboratory programme (LA/P/0082/2020) [doi.org/10.54499/LA/P/0082/2020], and under the R&D Unit funding programme (UID/06357/2025) [doi.org/10.54499/UID/06357/2025].

---

**Table S1:**
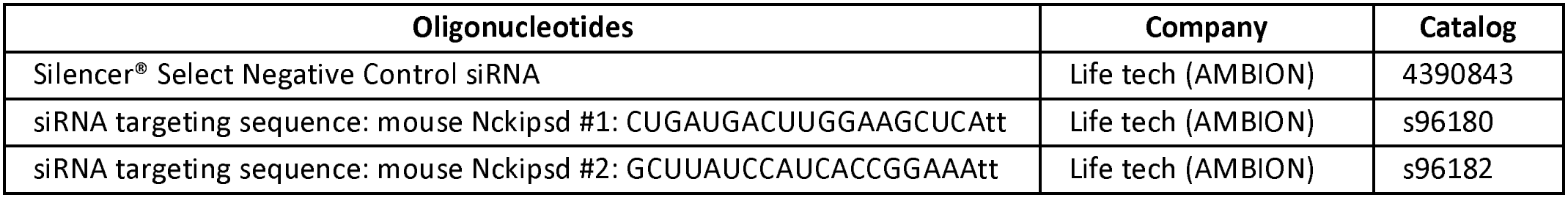
siRNAs used in this study.

**Table S2:** Antibodies used in this study.

| **Antibody** | **Dilution** | **Application** | **Company/Cat. No.** | **Species** |
|---|---|---|---|---|
| Mouse monoclonal anti-α-Actinin | 1:200 | IF | Sigma (cat #A7732) | Mouse |
| Polyclonal anti-IG-PEVK junction Titin | 1:200 | IF | Myomedix (TTN-5y) | Chicken |
| Mouse monoclonal anti-Desmin | 1:200 | IF | Dako (cat# Clone D33) | Mouse |
| Polyclonal anti-SCN4A (NaV1.4) | 1:200<br>1:200 | IF<br>WB | Alomone Labs (ASC-020) | Rabbit |
| Polyclonal anti-ArpC5L | 1:500 | WB | Proteintech (22025-1-AP) | Rabbit |
| Mouse monoclonal anti-ArpC5 | 1:500 | WB | Santa Cruz (sc-166760) | Mouse |
| Mouse monoclonal anti-GAPDH (6C5) | 1:1000 | WB | Thermo Fisher (AM4300) | Mouse |
| Mouse monoclonal anti-Vinculin | 1:1000 | WB | Sigma (cat #V9131) | Mouse |
| Goat anti-Rabbit IgG (H+L) Secondary Antibody, HRP | 1:5000 | WB | Thermo Fisher (31460) | Goat |
| Goat anti-Mouse IgG (H+L) Secondary Antibody, HRP | 1:5000 | WB | Thermo Fisher (32430) | Goat |
| Phalloidin 647 Alexa Fluor | 1:400 | IF | Thermo Fisher (A22287) | NA |
| DAPI | 1:10000 | IF | Sigma (cat #32670) | NA |

**Table S3:**
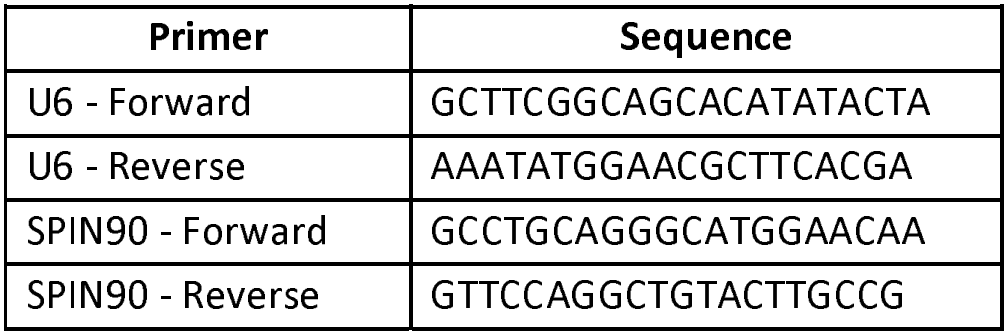
Primers used in this study.

## Notes

### Competing Interest Statement

The authors have declared no competing interest.

